# Carbon dioxide fixation is widespread in aerobic methanotrophs but limited by hydrogenase repression

**DOI:** 10.64898/2026.12.12.773503

**Authors:** Nadeesha Athukorala, Pok Man Leung, Surbhi Jain, Wei Wen Wong, Perran L.M. Cook, Joel R. Steele, Han-Chung Lee, Christopher K. Barlow, Iresha Hanchapola, Katherine J. Jeppe, Ralf B. Schittenhelm, Samuel Imisi Awala, Sung-Keun Rhee, Oliver Schmidt, Chris Greening

## Abstract

Aerobic methanotrophs naturally mitigate global methane emissions and can be industrially harnessed to convert methane into bioproducts. Some are metabolically versatile, capable of fixing carbon dioxide (CO_2_) and using alternative energy sources such as molecular hydrogen (H_2_). This raises the possibility of using methanotrophs to use mixed gas streams (e.g. biogas) as more affordable, sustainable alternatives to purified methane streams in gas fermentation technologies. However, it remains to be demonstrated whether methanotrophs are capable of co-converting these gases under high resource conditions. Here, we tested how the growth, gas conversion, and metabolic pathways of the methanotrophs *Methylosinus trichosporium* (Alphaproteobacteria), *Methylococcus capsulatus* (Gammaproteobacteria) and *Methylacidiphilum* (Verrucomicrobiota) responded to H_2_ and CO_2_ supplementation under methane- and oxygen-replete conditions. Stable isotope analyses confirmed that each strain fixed supplemental CO_2_, albeit to different extents, and constitutively expressed carboxylases (RuBisCO or phosphoenolpyruvate carboxylase). However, CO_2_ supplementation was not required for growth and only enhanced the growth of a verrucomicrobial strain. Conversely, while each strain encoded oxygen-tolerant or oxygen-insensitive hydrogenases, these enzymes were produced at or below the limit of detection, no H_2_ was consumed by any strain, and neither growth nor metabolomes responded to H_2_ under the conditions tested. Altogether, these findings indicate that CO_2_ fixation in methanotrophs is constitutive and active, but is limited by the repression of hydrogenases under CH_4_- and O_2_-replete conditions. This lends support to previous findings that H_2_ oxidation may be primarily a response to resource limitation in methanotrophs and suggests metabolic engineering or broader bioprospecting is needed if mixotrophic methanotrophs are to be developed for mixed waste gas conversion.

## Introduction

Aerobic methanotrophs naturally mitigate methane (CH_4_) emissions from diverse environments and are increasingly being harnessed for biotechnological methane capture. They provide pathways to directly convert methane gas into single-cell protein, bioplastics, or valuable chemicals (Deng *et al*. 2026). To perform bioconversion of CH_4_ at an industrial scale, CH_4_ can be sourced from natural gas. However, for such processes to be environmentally and economically sustainable, the source of methane must be renewable and cost efficient (Jain et al., 2023). In this respect, CH_4_-rich biogas from waste/wastewater treatment and landfills, alongside industrial gas streams with commercially unattractive low CH_4_ concentrations (e.g., coal mine drainage gas or natural gas- and crude oil-processing off gas), are promising feedstocks for methanotrophs (Su *et al*. 2005, WorldBank 2015, Cantera *et al*. 2019, Khoshnevisan *et al*. 2019). Multiple companies, including Unibio, String Bio, CIRCE, Mango Materials, and Calysta, are exploring waste streams for methanotrophic conversion. Such streams each contain mixtures of CH_4_ with carbon dioxide (CO_2_), molecular hydrogen (H_2_), and other gases. The most sustainable and lucrative bioprocesses would leverage metabolic flexibility of methanotrophs to co-convert these gases into bioproducts, rather than convert CH_4_ alone. To date, mixed waste gas conversion has not been demonstrated, even at a laboratory scale, and natural gas streams continue to be the focus of scale-up efforts.

Aerobic methanotrophs can theoretically convert the CO_2_ and H_2_ present in these streams. Biogas and industrial waste gases are typically rich in carbon dioxide (CO_2_), an abundant but less potent greenhouse gas (IPCC 2021, Saunois *et al*. 2025). A high CO_2_ concentration in the feed gas can be of advantage for the bioconversion of CH_4_ since CO_2_ can stimulate the growth of methanotrophs especially under continuous gas in and outflow (Khadem *et al*. 2011, Henard *et al*. 2021). Whereas most methanotrophs assimilate CH_4_-derived organic carbon (formaldehyde or formate), verrucomicrobial methanotrophs (e.g. *Methylacidiphilum*) assimilate CO_2_ instead (Khadem et al. 2011). Moreover, some proteobacterial methanotrophs assimilate CO_2_ alongside CH_4_, with CO_2_ fixation required for the growth of *Methylococcus capsulatus* (Anthony 1982, Khadem *et al*. 2011, Yang *et al*. 2013, Henard *et al*. 2021). However, CO_2_ is also the product of CH_4_ dissimilation by methanotrophs and thus accumulates during their growth. In a biotechnological context, the net-production of CO_2_ by methanotrophs should be minimized while redirecting more carbon towards the production of crude biomass or valuable metabolites. Recently, methanotrophs of the Verrucomicrobiota and Alphaproteobacteria have been demonstrated to convert CH_4_ and H_2_ simultaneously (Shah *et al*. 1995, Carere *et al*. 2017, Mohammadi *et al*. 2017, Hakobyan *et al*. 2020, Peterse *et al*. 2025). H_2_ is a particularly promising co-substrate for methanotrophs, given it is a potent energy source that is a major component of biogas, syngas, and flue emissions and can also be produced electrochemically (Jain *et al*. 2023, Patel, Kalia, and Lee 2023). Blended with CH_4_ and CO_2_ rich gas mixtures, H_2_ has the potential to improve carbon use efficiency and to limit net production of CO_2_ during the bioconversion of CH_4_. Oxygen (O_2_) is the fourth component that needs to be considered when optimizing the growth of methanotrophs under methanotrophic (CH_4_ ± CO_2_) or mixotrophic (CH_4_ + H_2_ ± CO_2_) conditions. O_2_ is needed in the conversion of CH_4_ to methanol, the initial step in aerobic CH_4_ oxidation mediated by particulate and soluble methane monooxygenases (Koo and Rosenzweig 2021). Furthermore, O_2_ is needed as a terminal electron acceptor of the aerobic electron transport chain.

It is yet unclear to what extent the metabolic versatility of these methanotrophs is useful industrially. In natural ecosystems, methanotrophs encounter fluctuating gas concentrations, typically characterized by opposing gradients of O_2_ and CH_4_ (Reis *et al*. 2024), and have evolved various metabolic strategies to adapt to such fluctuating conditions (Schmitz *et al*. 2021, Reis *et al*. 2024, Peterse *et al*. 2025, Awala and Dunfield 2026). H_2_ metabolism is particularly important during resource limitation: H_2_ oxidation and hydrogenase expression are enhanced by hypoxia (O_2_ limitation) in both proteobacterial and verrucomicrobial methanotrophs (Carere *et al*. 2017, Mohammadi *et al*. 2017, Carere *et al*. 2019; Hakobyan *et al*. 2020; Picone *et al*. 2021; Peterse *et al*. 2025). During hypoxia, CH_4_-limitation further enhanced hydrogenase expression in the alphaproteobacterial methanotroph *Methylocystis bryophila* (Peterse *et al*. 2025). H_2_ can supply reductant for methane monooxygenases but also enables aerobic respiration and potentially carbon fixation to continue even in the absence of methane (Shah *et al*. 1995; Hanczár *et al*. 2002; Carere *et al*. 2017; Schmitz *et al*. 2021). By contrast, it remains to be explored whether methanotrophs can simultaneously consume these gases under industrially preferred CH_4_- and O_2_-replete conditions, where growth and methane conversion are highest (Carere *et al*. 2017). In contrast to natural systems, gas supply can be largely controlled through various reactor designs (e.g., fed batch reactors and continuous stirred-tank reactors with continuous gas inflow and outflow) to optimize productivity (e.g., growth rate), efficiency (e.g., growth yield) and operational costs (Strong *et al*. 2016). The ideal methanotroph for industrial purposes would be one that can simultaneously use high levels of CH_4_, CO_2_, and H_2_ available in mixed waste gas streams, alongside a high O_2_ supply. But to date, it is unclear if such a strain exists. To address this, here we tested how H_2_ and CO_2_ supplementation influences the growth, gas conversion, and metabolic pathways of methanotrophs under O_2_- and CH_4_-replete conditions. We selected four ecologically and phylogenetically disparate methanotrophs that differed in their carbon assimilation pathways and hydrogenase repertoire **(Table 1)**.

**Table 1:** Taxonomy and physiology of Methylococcus capsulatus Bath, Methylosinus trichosporium

| **Strain** | **Taxonomy** | **C-assimilation<sup>b</sup>** | **Hydrogenases<sup>c</sup>** | **References<sup>d</sup>** |
|---|---|---|---|---|
| Bath | P/G | RuMP, CBB | 1d, 3d | A, B, C |
| OB3b | P/A | Ser, EMC | 1d, 1h, 2b, 3b | D, E, F |
| IT6 | V/V | CBB | 1d, 3b | G, H |
| IT5 | V/V | CBB | 1d, 3b | G |

OB3b, *Methylacidiphilum caldifontis* IT6 and *Methylacidiphilum infernorum* IT5<sup>a</sup>
<sup>a</sup>Taxonomy: P/G, Pseudomonadaota (phylum) / Gammaproteobacteria (class); P/A, Pseudomonadota / Alphaproteobacteria; V / V, Verrucomicrobiota / Verrucomicrobiia.
<sup>b</sup>Carbon assimilation: RuMP, Ribulose Monophosphate Pathway (formaldehyde is fixed); CBB, Calvin-Benson-Bassham Cycle (CO<sub>2</sub> is fixed); Ser, Serine Cycle (formate and CO<sub>2</sub> are fixed); EMC, Ethylmalonyl-CoA Pathway (CO<sub>2</sub> is fixed).
<sup>c</sup>Groups of [NiFe] hydrogenases and their assumed characteristics: 1d (large subunit: HyaB) – O<sub>2</sub>-tolerant, membrane-bound, quinone-reducing; 1h (HhyL) – O<sub>2</sub>-insensitive, membrane-associated, high affinity; 2b (HupV) – O<sub>2</sub>-insensitive, soluble, sensory; 3b (HyhL) – O<sub>2</sub>-sensitive, soluble, NAD(P)-oxidizing; 3d (HoxH) – O<sub>2</sub>-tolerant, soluble, NAD(P)-reducing (Greening *et al.* 2016, Jespersen *et al.* 2025).
<sup>d</sup>References: A, (Chistoserdova 2011); B, (Henard *et al.* 2021); C, (Hanczár *et al.* 2002); D, (Yang *et al.* 2013); E, (Matsen *et al.* 2013); F, (Carere *et al.* 2017); G, (Awala *et al.* 2021); H, (Awala *et al.* 2023).

## Materials and Methods

### Cultivation of methanotrophs

Unless stated otherwise, methanotrophs were cultivated in 120 mL serum vials containing 20 mL of either nitrate mineral salt medium (pH 6.8) for *Methylococcus capsulatus* Bath and *Methylosinus trichosporium* OB3b or low salt medium (pH 2.0) for *Methylacidiphilum infernorum* IT5 and *Methylacidiphilum caldifontis* IT6 (Dalton and Whittenbury, 1976; Awala *et al*. 2021). Serum vials were sealed with bromobutyl rubber stoppers (new stoppers were boiled three times in 0.1 M NaOH) and aluminium caps under ambient air conditions. The air in the headspace was supplemented with CH_4_ at a final concentration of 20% v/v using 60 mL syringes equipped with disposable filters (0.22 µm) and needles. Cultures were incubated at optimum incubation temperatures (*M. capsulatus*, 37 °C, *M. trichosporium*, 30 °C, *M. infernorum* and *M. caldifontis*, 55 °C) with shaking (200 rpm) throughout all experiments.

### Stable isotope fractionation analysis

For stable isotope fractionation analysis, precultures and main experimental cultures of *M. capsulatus*, *M. trichosporium*, and *M. caldifontis* were prepared in 1 L Schott bottles containing 100 mL of the respective medium. Bottles were sealed with NaOH treated chlorobutyl rubber stoppers and GL 45 open topped screw caps under ambient air conditions. Bottles for precultures were supplemented with 20% CH_4_ in the headspace, and when reaching the stationary phase, these cultures were used to inoculate the main experimental cultures (initial OD_600_ of ∼0.02). For each of the three methanotrophs three treatments were set up in triplicate. Each treatment was supplemented with CH_4_ at a final concentration of 10% v/v. In addition, CO_2_ was supplemented at a final concentration of 0%, 2.5% and 10% v/v respectively. Nitrogen gas (N_2_, 99.9% purity) was used to establish equivalent headspace pressures in all treatments. Cultures were harvested at stationary phase by centrifugation at 10000 rpm for 20 min at 4 °C. Supernatants were discarded, and cell pellets were resuspended in 1x PBS buffer, followed by another round of centrifugation at 10000 rpm for 20 min at 4 °C. Resulting cell pellets were stored at −20 °C until freeze-dried.

The carbon content and delta ^13^C-carbon (δ^13^C) values of the cell culture samples were determined by weighing and encapsulating the samples in tin capsules, followed by analysis using an ANCA GSL2 elemental analyzer interfaced with a Hydra 20–22 continuous-flow isotope ratio mass spectrometer (IRMS; Sercon Ltd., UK). The analytical precision for δ^13^C was ±0.2‰ (1 SD; n = 5). To ensure isotopic accuracy, internal standards (including sucrose, gelatin, and bream) were analyzed alongside the samples. These standards were calibrated against internationally recognized reference materials (USGS40, USGS41, and IAEA C-6). All δ^13^C values are reported relative to the Vienna Pee Dee Belemnite (VPDB) standard.

Gas samples for δ^13^C-CO_2_ and δ^13^C-CH_4_ analysis were collected in 12 mL gas-tight glass vials (Labco Exetainers). For δ^13^C-CO_2_ analysis, six aliquots were analyzed from each vial using a GasBench II coupled to a continuous-flow isotope ratio mass spectrometer (Delta V Advantage, Thermo Scientific). The reported δ^13^C-CO_2_ value was the mean of the final three measurements. Duplicate aliquots of an internal CO_2_ working gas were analyzed every 15 samples to monitor and correct for instrumental drift. The δ^13^C value of this gas had previously been calibrated against an acidified aqueous bicarbonate standard, whose value was determined by EA-IRMS using USGS44, USGS41 and NBS19 reference materials. Analytical precision for δ^13^C-CO_2_ was ±0.2‰.

For δ^13^C-CH_4_ analysis, CH_4_ from the 12 mL Exetainers was extracted and concentrated using an automated trace-gas pre-concentrator (PreCon, Thermo Scientific). The concentrated CH_4_ was oxidized to CO_2_ in the PreCon combustion furnace before analysis by isotope ratio mass spectrometry. Internal CH_4_ gas standards spanning −66.5‰ to −23.9‰ VPDB, calibrated at the Biogeochemical Facility, School of Earth and Ocean Sciences, University of Victoria, were analyzed in triplicate alongside the samples. Precision for repeated analysis of the same CH_4_ gas was ±0.2‰.

### Cultivation of methanotrophs at contrasting headspace gas concentrations

Precultures for all four methanotrophs were grown with 20% CH_4_ (v/v) in the headspace as described under “cultivation of methanotrophs”. When reaching stationary phase, precultures were used to inoculate experimental test cultures (initial OD_600_ of ∼0.04). The air in the headspaces was supplemented with treatments-specific concentrations of CH_4_, CO_2_, and H_2_. Due to laboratory constraints, we chose to grow the methanotrophs under closed batch conditions and with high initial concentrations of CH_4_ (10% v/v) and O_2_ (∼16% v/v) rather than continuously purging the headspace of the incubation flasks. The five specific treatments as follows (with all gas composition in v/v): M (10% CH_4_), MH (10% CH_4_ and 10% H_2_), MC (10% CH_4_ and 5% CO_2_), MHC (10% CH_4_, 10% H_2_ and 5% CO_2_), and HC (10% H_2_ and 5% CO_2_). N_2_ was used to establish equivalent headspace pressures in all five treatments. Three replicates were established for all CH_4_-containing treatments and two replicates for Treatment HC. The growth of cultures was monitored by measuring OD_600_ using a spectrophotometer (Eppendorf BioSpectrometer) relative to media blanks.

OD_600_ measurements were analyzed separately for each experimental condition. OD values were transformed using the natural logarithm [ln (OD_600_)], and the exponential growth phase was identified for each biological replicate. Linear regression of ln (OD_600_) versus time was performed for the exponential phase, with the slope of the regression line representing the growth rate (μ) of each replicate. Growth rates from three biological replicates were expressed as mean ± SD. Differences in growth rates and yields between experimental conditions were assessed using one-way ANOVA. For the specified pairwise comparisons, Fisher’s least significant difference test was used to obtain unadjusted p-values, while the Holm-Šídák statistical test was used to calculate adjusted p-values. A p-value < 0.05 was considered statistically significant.

### Gas chromatography

Methane, hydrogen, and carbon dioxide consumption or production were monitored with a gas chromatograph (GC) (Valco Instruments Co. Inc. United States) equipped with two main columns: Shincarbon ST Packed Column (100/120 mesh, 0.085” ID,1/8” OD) and Molesieve 5A Packed Column (80/100 mesh, 0.085” ID,1/8” OD). The GC system was equipped with a thermal ionization detector with argon as the carrier gas. The upper and lower quantification limits of the GC were 1.0 × 10^3^ and 2.0 × 10^5^ ppmv, respectively. One milliliter of gas was periodically sampled from the headspace of each culture vial using a needled syringe. Injection of gas samples into the GC was performed either manually (for *M. trichosporium*, *M. infernorum* and *M. caldifontis*) or using an autosampler (for *M. capsulatus*).

### Proteomic and metabolomic cell harvesting

Untargeted comparative proteomics and metabolomics analyses were performed on *M. capsulatus*, *M. trichosporium* and *M. infernorum* cultured under four different conditions: M (10% CH_4_); MH (10% CH_4_ and 10% H_2_); MC (10% CH_4_ and 5% CO_2_); and MHC (10% CH_4_, 10% H_2_ and 5% CO_2_). Four replicates were maintained per condition. Two batches of cultures were inoculated from the same preculture with one batch used for proteomics and the other batch for metabolomics. The cell biomasses of all cultures were normalized according to the lowest OD_600_ recorded in each experiment. Cells were harvested during the early exponential phase by centrifugation (Sorvall Lynx 6000 high-speed centrifuge; Thermo Fisher Scientific) at 17, 217 x g for 20 min at 4 °C. The supernatant was carefully pipetted out, and the remaining cells were resuspended in 15 mL of chilled 1 x phosphate-buffered saline (PBS). For proteomics analysis, the washing step was repeated once. The washed cells were then resuspended in 1 mL of chilled 1 x PBS and collected by centrifugation at 9600 x g for 20 mins at room temperature. The resulting cell pellets were flash-frozen in liquid N_2_ and stored at −20 °C until downstream analysis.

### Comparative proteomics analysis

Cell pellets were processed for bottom-up proteomic analysis using suspension-trapping (S-Trap; ProtiFi, Fairport, NY, USA) according to the manufacturer’s instructions, with trypsin used for proteolytic digestion (HaileMariam et al. 2018). Protein concentrations were determined by bicinchoninic acid (BCA) assay before sample preparation, and peptide concentrations following digestion and clean-up were measured using a NanoDrop spectrophotometer using A280 and SCOPES. Indexed retention time (iRT) peptides were included in the samples prior to LC-MS/MS analysis. For *Methylococcus capsulatus*, 100 µg of protein was processed per sample.

Peptides were analyzed by nano-liquid chromatography coupled to tandem mass spectrometry (nanoLC-MS/MS) using an Orbitrap Exploris 480 mass spectrometer (Thermo Fisher Scientific). *M. capsulatus* samples were analyzed using a Vanquish Neo nanoLC system, whereas *Methylosinus trichosporium* and *Methylacidiphilum infernorum* samples were analyzed using a Dionex Ultimate 3000 RSLCnano system. Peptides were loaded onto an Acclaim PepMap 100 trap column (100 µm × 2 cm, C18, 5 µm, 100 Å) and separated using an Acclaim PepMap RSLC analytical column (75 µm × 50 cm, C18, 2 µm, 100 Å; Thermo Fisher Scientific). Data were acquired using data-dependent acquisition methods incorporating FAIMS (−45, −75 CV). Peptide loads were 1.5 µg on-column for *M. capsulatus* and 1 µg for *M. trichosporium* and *M. infernorum*.

Raw LC-MS/MS data were processed using FragPipe v20.0. MS/MS spectra were searched using MSFragger v3.8 for *M. capsulatus* and *M. infernorum* and MSFragger v3.5 for *M. trichosporium*. Peptide-spectrum matches were evaluated using Percolator and protein identifications were controlled at a false discovery rate (FDR) of 1% (Kong *et al*. 2017, da Veiga Leprevost *et al*. 2020, Käll *et al*. 2007, Cox *et al*. 2014). Methionine oxidation and protein N-terminal acetylation were included as variable modifications. Cysteine carbamidomethylation was specified as a fixed modification for the *M. trichosporium* and *M. infernorum* searches.

Database research was conducted against organism-specific protein sequence databases. *M. capsulatus* spectra were searched against an *M. capsulatus* ATCC 33009 database containing common contaminants and decoy sequences. *M. trichosporium* spectra were searched against a UniProt *M. trichosporium* OB3b database. The *Methylacidiphilum* IT5 samples were searched against the UniProt TrEMBL *M. infernorum* V4 database, which was used as the available closely related reference proteome.

Label-free protein quantification was performed using the FragPipe LFQ workflow. For *M. capsulatus*, quantification was performed using IonQuant v1.9.8 with match-between-runs and MaxLFQ with a minimum of two ions. For *M. infernorum*, IonQuant v1.9.8 was used with the LFQ match-between-runs workflow and normalization (Yu et al. 2021).

Downstream statistical analysis and quality control of the proteomics data were performed using LFQ-Analyst a member of the Monash Analyst Suites (HaileMariam et al. 2018; Zhang et al., 2023; Hsiao et al., 2024). Contaminant and decoy identifications and low-confidence protein identifications were removed before analysis, together with proteins that were not consistently identified across the dataset. LFQ intensities were log2-transformed, and samples were grouped according to experimental condition. Missing abundance values were imputed using a missing-not-at-random approach based on random sampling from a left-shifted Gaussian distribution positioned 1.8 standard deviations below the observed abundance distribution with a width of 0.3 standard deviations. For the *M. infernorum* dataset, variance-stabilizing normalization was additionally applied to reduce residual loading bias. Differential protein abundance was assessed using protein-wise linear models with empirical Bayes moderation implemented in the limma package. P-values were corrected for multiple testing using the Benjamini-Hochberg procedure. Proteins were considered significantly differentially abundant at an adjusted p-value <0.05 and an absolute log2 fold change ≥1. Downstream analysis of integrated proteome datasets for *M. capsulatus*, *M. trichosporium* and *M. infernorum w*as conducted using Perseus computational platform version 2.1.6.0 (Tyanova *et al*. 2016). Maxquant LFQ intensities were first filtered for contaminants and subsequently annotated prior to log_2_ transformation. Proteins were then filtered based on valid values, retaining only those detected in at least two biological replicates per condition.

For estimation of relative protein abundance within each proteome, intensity-based absolute quantification (iBAQ) values were generated using IonQuant within the FragPipe analysis workflow. IonQuant-derived iBAQ intensities were used to rank proteins according to their relative abundance within each sample. Relative iBAQ values were subsequently calculated by normalizing the iBAQ intensity of each protein to the summed iBAQ intensity of quantified proteins within the corresponding sample.

Hydrogenase sequences were identified by searching proteins of interest against an in-house curated hydrogenase database using DIAMOND v0.9.22. Alignments were filtered according to Lappan et al. (2023), requiring at least 80% query or subject coverage and minimum sequence identities of 60% for [FeFe]-hydrogenases and group 4 [NiFe]-hydrogenases and 50% for [Fe]-hydrogenases and other [NiFe]-hydrogenases. Hydrogenase subunits were subsequently classified using conserved-domain searches against the NCBI Conserved Domain Database.

### Comparative metabolomics analysis

Polar metabolites were extracted using 200 µL ice-cold 2:6:1 chloroform:methanol:water containing 2 µM CHAPS/CAPS/PIPES as internal standards. Three freeze/thaw cycles were conducted by snap freezing in liquid nitrogen, thawing on ice and vortexing to lyse cells. Samples were then mixed at 4°C for 15 min at 2000 rpm (Thermomixer, Eppendorf) and centrifuged at 4°C and 20,000 g for 10 min. The resulting supernatants were transferred to HPLC vials for analysis.

Samples were randomized for LC-MS, with a pooled biological quality control (PQC) run every 6^th^ sample to monitor instrument performance across the run. Untargeted polar metabolites were resolved by hydrophilic interaction liquid chromatography coupled to high-resolution mass spectrometry (LC−MS) (Srivastava *et al*. 2017). Chromatographic separation was achieved with a polymeric HILIC column (iHILIC®-(P) Classic, HILIC Column, PEEK,150×4.6mm, 5µm, 200Å) at 25°C with a gradient elution of 20 mM ammonium carbonate (A) and acetonitrile (B) (linear gradient time-%B as follows: 0 min-80%, 15 min-50%, 18 min-5%, 21 min-5%, 24 min-80%, 32 min-80%) on an Ultimate 3000 UHPLC (Thermo Fisher Scientific, Australia). The flow rate was maintained at 500 μL/min. Samples were kept at 6 °C in the autosampler and 10 μL injected for analysis. Mass spectrometry was performed on a Q-Exactive Plus Orbitrap (Thermo Fisher Scientific, Australia) in MS1 polarity switching mode. The instrument was operated at 70,000 resolution with the following conditions: Electrospray ionization voltage: 4kV in positive and −3.5kV in negative mode, capillary temperature: 300°C; sheath gas: 50; Aux gas: 20; sweep gas: 2; probe temp: 120°C.

To support metabolite identification, a standard library of ∼400 metabolites was analyzed before sample testing and accurate retention times for each standard were recorded. This standard library also forms the basis of a retention time prediction model used to provide putative identification of metabolites not contained within the standard library (Creek *et al*. 2011). Acquired data were processed for untargeted metabolomics using open-source software IDEOM, which initially used *msConvert* (*ProteoWizard*) to convert raw LC-MS files to *mzXML* format and *XCMS* to pick peaks to convert to *peakML* files (Chambers *et al*. 2012; Creek *et al*. 2012). *Mzmatch* was subsequently used for sample alignment and filtering (Scheltema *et al*. 2011).

Downstream analysis was performed using Metaboanalyst version 6.0 (https://www.metaboanalyst.ca/). No data filtering was performed. Missing peak intensity values were assumed to be below the detection limit and replaced with one-fifth of the lowest measured value for each metabolite. Data were normalized by dividing all metabolite intensity values by the median intensity per sample (median normalization), followed by log2 transformation and auto scaling. For pairwise comparisons, volcano plots for each comparison were generated and Student’s t-test was performed using a fold change (FC) threshold of 1 and P-value threshold of 1. For the metabolites of interest in each strain, separate analyzes were performed in Metaboanalyst version 6.0 using the same criteria but without median normalization. The KEGG.REST 614 module of Biopython70 was used to retrieve associated pathway and module annotations using 615 KEGG compound IDs sourced from IDEOM v21. Data visualization was performed in GraphPad Prism 10.6.1.

Metabolomics analysis focused on the carbon assimilation pathways present in each methanotroph: the RuMP and CBB cycles in *M. capsulatus*, the serine cycle in *M. trichosporium*, and the CBB cycle in *M. infernorum*. Pathway coverage was determined based on the number of metabolites detected relative to the total number of metabolites assigned to each pathway in the KEGG reference database. In addition, key energy-related metabolites including ATP, NADH, NADPH and FADH_2_, were analyzed in all three methanotrophs. The number of significantly altered metabolites was also determined for each pathway.

## Results and Discussion

### Phylogenetically diverse methanotrophs each assimilate CO_2_ to varying extents

We performed an isotope fractionation analysis to demonstrate both the ability to fix CO_2_ and the relative extent of CO_2_ fixation versus assimilation of formaldehyde or formate of three phylogenetically distinct methanotrophs known to differ in their primary pathway of carbon assimilation **(Table 1)**. Each methanotroph was cultivated in the presence of 10% CH_4_ and varying concentrations of supplemental CO_2_ (0%, 2.5% or 10%). CO_2_-fixing methanotrophs rely on CO_2_ derived from CH_4_ oxidation in the absence of supplemental CO_2_.

In contrast, supplemental CO_2_ or CO_2_ derived from CH_4_ oxidation can be incorporated into biomass in treatments with CO_2_ addition. Due to the lower (i.e., more negative) δ^13^C values of the supplemented CH_4_ (−51.9 ± 1.5 ‰) compared to the supplemented CO_2_ (−10.55 ± 0.05 ‰), we expected to observe progressively higher (i.e., less negative) δ^13^C values with increasing concentrations of supplemental CO_2_ for each methanotroph if CO_2_ fixation was ongoing. For all three methanotrophs, progressively higher δ^13^C values were measured with increasing availability of supplemental CO_2_ **(Fig. 1 & Supplementary Data S1)**. Thus, all three tested methanotrophs fixed CO_2_.

**Fig 1.**
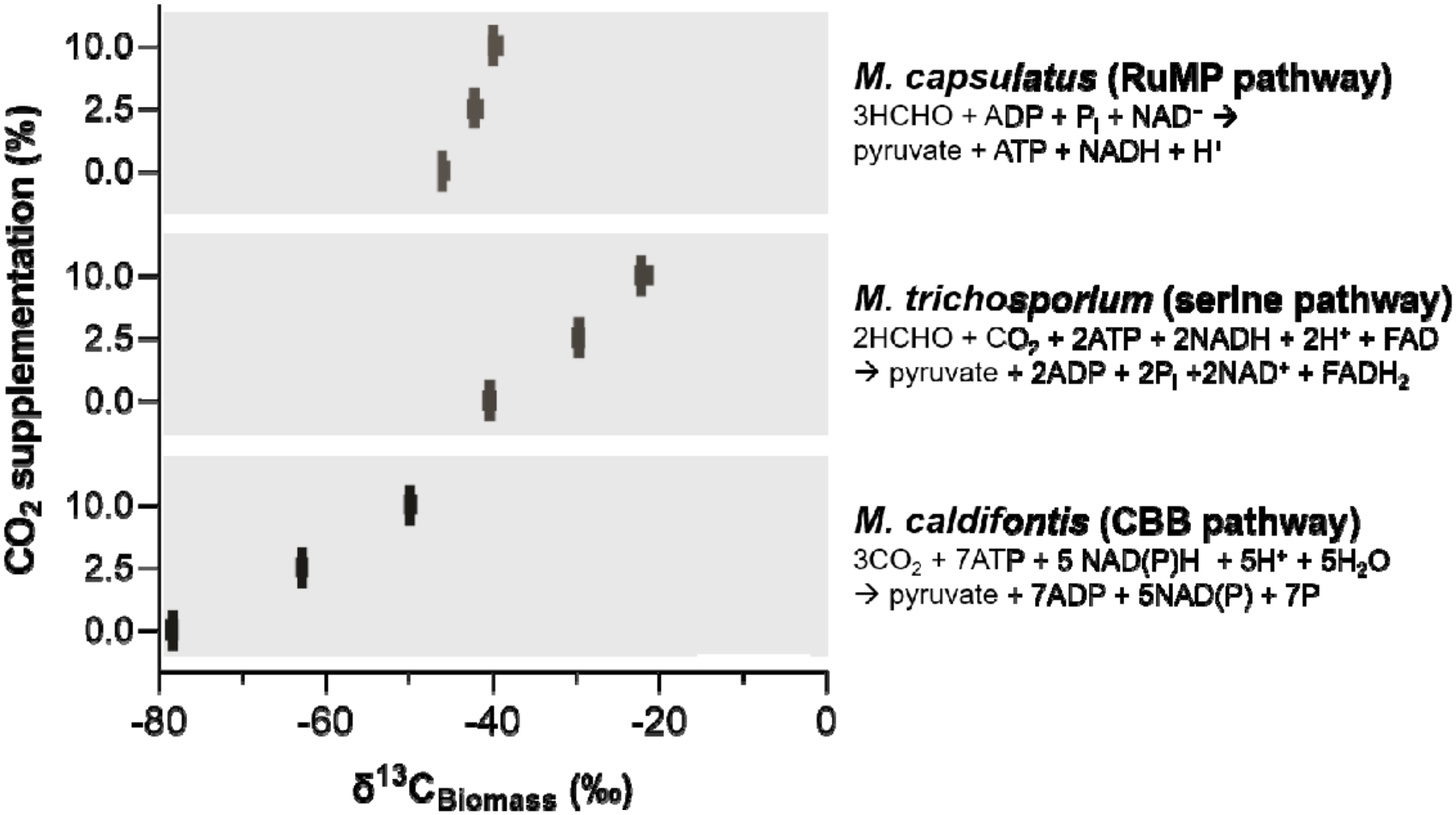
Carbon isotopic fractionation analysis of *Methylococcus capsulatus* Bath, *Methylosinus trichosporium* OB3b and *Methylacidiphilum caldifontis* IT6. Mean δ^13^C values (± SD) of methanotrophs cultivated with 10% CH_4_ and varying concentrations of supplemental CO_2_ (see Supplementary Data S1 for source data). CH_4_ and CO_2_ used for cultivation had δ^13^C values of −51.9 ‰ ± 1.5 ‰ and −10.55 ‰ ± 0.05 ‰, respectively. Stoichiometries and ATP requirements per mol pyruvate of major carbon assimilation pathways used by methanotrophs are also shown (Strøm et al., 1974).

The extent of carbon fixation varied between the strains. The average absolute differences in δ^13^C values at 0% and 10% supplemental CO_2_ were highest for *M. caldifontis* (28.6 ‰), followed by *M. trichosporium* (18.4 ‰) and *M. capsulatus* (6.2 ‰) **(Fig. 1)**. This observed pattern matched with the primary carbon assimilation pathways and associated energy requirements in methanotrophs **(Fig. 1)**. Verrucomicrobial methanotrophs like *M. caldifontis* rely on the Calvin-Benson-Bassham (CBB) cycle (Khadem *et al*. 2011). Thus, carbon assimilation in *M. caldifontis* was restricted to the fixation of supplemental and/or CH_4_-derived CO_2_, explaining the prominent differences in δ^13^C values in the three different treatments of *M. caldifontis* **(Fig. 1)**. Formate derived from CH_4_ oxidation and CO_2_ are assimilated in the serine cycle, which is the major carbon assimilation pathway in alphaproteobacterial methanotrophs like *M. trichosporium* (Anthony 1982). In addition, *M. trichosporium* fixes some CO_2_ via the ethylmalonyl-CoA pathway to replenish metabolites in the serine cycle (Anthony 2011, Samanta *et al*. 2024). Theoretically, during methanotrophic growth, about 60% and 100% of carbon are derived from CO_2_ in *M. trichosporium* and *M. caldifontis*, respectively (Yang *et al*. 2013, Awala *et al*. 2023). This was reflected by the overall smaller differences in δ^13^C values of unsupplemented and CO_2_-supplemented treatments of *M. trichosporium* in comparison to that of *M. caldifontis*. The gammaproteobacterial methanotroph *M. capsulatus* assimilates formaldehyde derived from the oxidation of CH_4_ via the energetically efficient RuMP pathway and CO_2_ via the energetically expensive CBB cycle (Anthony 1982, Henard *et al*. 2021). However, the comparatively small differences in δ^13^C values of unsupplemented and CO_2_-supplemented treatments of *M. capsulatus* underscore that the RuMP pathway is the predominant assimilatory pathway and only minor amounts of CO_2_ are fixed via the CBB cycle **(Fig. 1)**.

δ^13^C values of *M. capsulatus*, *M. trichosporium* and *M. caldifontis* in the absence of supplemental CO_2_ were −45.9 ‰ ± 0.2 ‰, −40.4 ‰ ± 0.2 ‰ and −78.4 ‰ ± 0.3 ‰, respectively **(Fig. 1)**, indicating varying degrees of discrimination against ^13^C-carbon during assimilation. The low δ^13^C values of *M. caldifontis* underscored that ribulose-1,5-bisphosphate carboxylase/oxygenase (RuBisCO), the CO_2_ fixing enzyme in the CBB cycle, favors ^12^C-carbon while strongly discriminating against ^13^C-carbon (Garcia *et al*. 2024). In contrast, no discrimination against ^13^C-carbon was observed for *M. capsulatus* and *M. trichosporium*, underscoring that RuBisCO was marginally involved in carbon assimilation and absent, respectively. In fact, δ^13^C values of *M. capsulatus* and *M. trichosporium* were higher than that of the supplemented CH_4_ (−51.9 ± 1.5 ‰), suggesting that residual carbon with higher δ^13^C values (e.g., atmospheric CO_2_) was incorporated in addition to CH_4_-derived carbon.

### CO_2_- and H_2_ addition minimally affects growth and gas consumption under CH_4_- and O_2_-replete conditions

Having demonstrated that CO_2_ is incorporated during methanotrophic growth to varying extents, we tested whether supplemental CO_2_ (5% CO_2_ v/v) has a stimulatory effect on the growth of these methanotrophs on CH_4_. We included a second verrucomicrobial methanotroph, *M. infernorum* IT5, with comparable genomic features to that of *M. caldifontis* into our analysis. Since CO_2_ is not an energy source, we expected marginal effects of supplemental CO_2_ on the maximum growth yields. In fact, growth yields for each methanotroph were comparable in treatments with and without supplemental CO_2_ (see MC and M in **Supplementary Fig. S1**, **Supplementary Data S2)**. In contrast to the marginal effect on growth yields, supplemental CO_2_ clearly reduced the lag phase of *M. caldifontis* **(Supplementary Fig. S1D)**, and its specific growth rate was modest but significantly higher when CO_2_ was provided initially **(Table S1)**. Surprisingly, a similar stimulatory effect of supplemental CO_2_ was neither observed for the other verrucomicrobial methanotroph *M. infernorum* nor *M. capsulatus* and *M. trichosporium* **(Supplementary Fig. S1)**. Thus, even though these methanotrophs can each fix CO_2_, the effects of CO_2_ supplementation were generally negligible with exception of one species-specific stimulation.

Given H_2_ is an additional source of energy and reductant and can support methanotrophic growth and carbon fixation (Carere *et al*. 2017, Hakobyan *et al*. 2020), we also tested the effect of supplemental H_2_ on the growth of the four methanotrophs under the same experimental conditions as described above. H_2_ did not significantly affect growth on methane, neither in the presence nor absence of supplemental CO_2_, despite the genomic potential of these methanotrophs to utilize H_2_ **(Supplementary Fig. S1 & Table S1)**. Furthermore, no growth was observed in treatments with H_2_ and CO_2_ as the sole source of energy and carbon, respectively **(Supplementary Fig. S1)**, indicating that CH_4_ was essential as a source of carbon and/or energy to support growth of the tested methanotrophs under the experimental conditions.

We subsequently repeated these experiments to measure variations in headspace concentrations of CH_4_, CO_2_ and H_2_ under each condition **(Fig. 2 & Supplementary Data S3)**. CH_4_ was readily consumed by *M. capsulatus*, *M. trichosporium* and *M. infernorum*, with no pronounced effect of CO_2_ and/or H_2_ supplementation. In contrast, CH_4_ was consumed faster in *M. caldifontis* treatments with supplemental CO_2_ compared to those without **(Fig. 2)**. That *M. caldifontis* but none of the other three methanotrophs showed accelerated CH_4_ consumption in treatments with supplemental CO_2_ perfectly aligned with the contrasting effects of supplemental CO_2_ on growth of these methanotrophs **(Supplementary Fig. S1)**. The stimulatory effect of supplemental CO_2_ on the growth and CH_4_ consumption of *M. caldifontis* may be explained with limited availability of CO_2_, essential for assimilation, early in the batch incubations without supplemental CO_2_. This is supported by the observation that CO_2_ derived from the oxidation of CH_4_ only slowly accumulated in *M. caldifontis* treatments without supplemental CO_2_ **(Fig. 2)**. However, detectable CO_2_ accumulation was also delayed in treatments without supplemental CO_2_ of *M. infernorum* and *M. trichosporium* **(Fig. 2)**. Since CO_2_ is essential for growth of *M. infernorum* and *M. trichosporium* as well **(Table 1)**, it remained unresolved why these methanotrophs did not show accelerated growth and CH_4_ consumption in the presence of supplemental CO_2_. An explanation for the contrasting effect of supplemental CO_2_ could be that *M. infernorum* and *M. trichosporium* are better adapted to low CO_2_ concentrations compared to *M. caldifontis*, potentially due to a higher affinity for CO_2_ of the CO_2_ fixing enzymes. However, further experimentation would be needed to address this hypothesis. H_2_ was not consumed by the four methanotrophs in any of the treatments receiving H_2_ supplementation **(Fig. 2)**, explaining why we could not observe any stimulatory effect of H_2_ on the growth of the four methanotrophs under our experimental conditions **(Supplementary Fig. S1)**. CO_2_ generally accumulated during batch incubation in all treatments containing CH_4_ **(Fig. 2)**, indicating that only a fraction of the carbon derived from the oxidation of CH_4_ was incorporated into biomass. The remainder of the CH_4_-derived carbon was likely completely oxidized to CO_2_, resulting in net CO_2_ production despite the ability of the four methanotrophs to fix (i.e., consume) CO_2_ **(Fig. 1)**.

**Fig 2.**
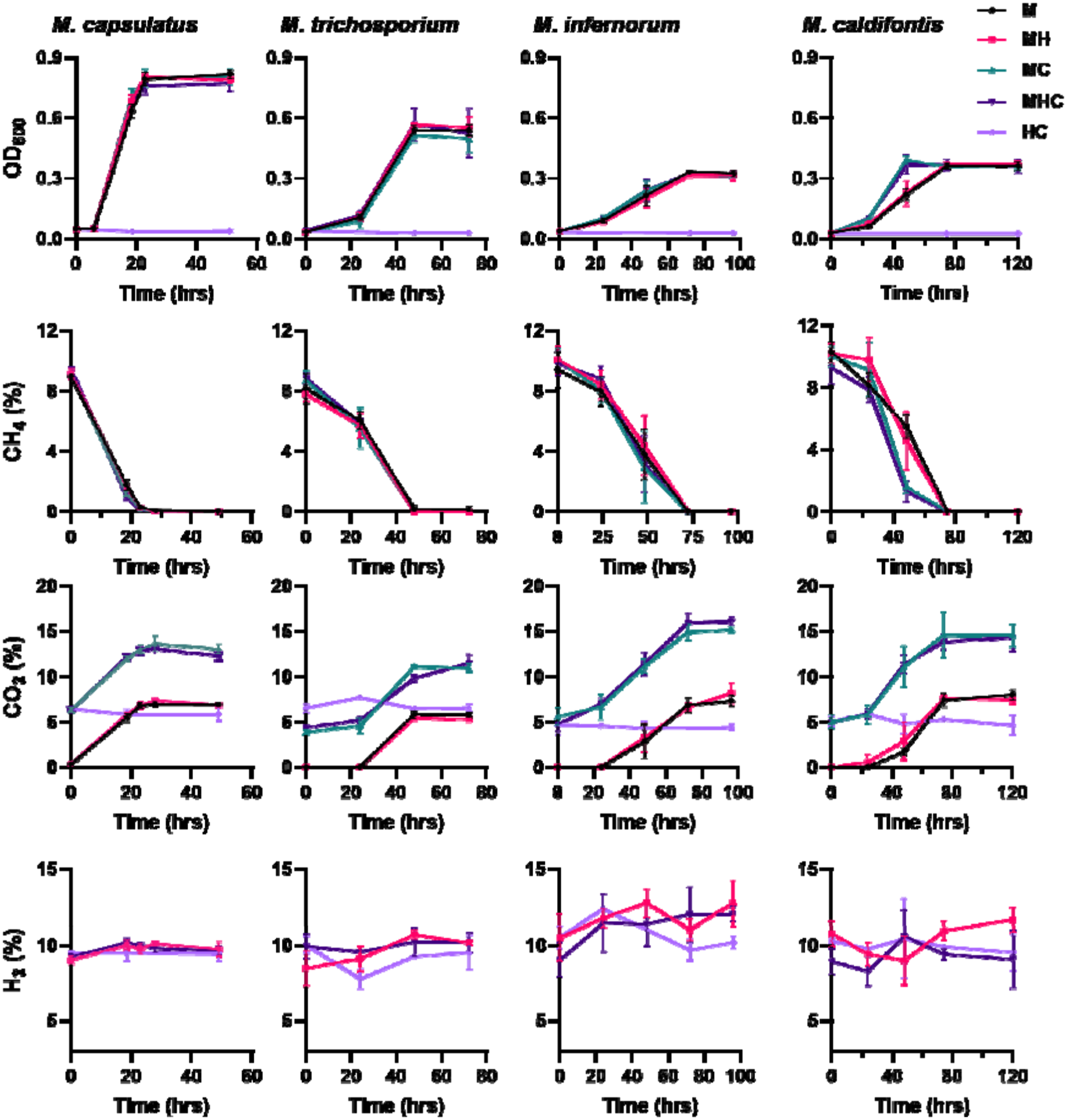
Growth and gas concentrations over time. Treatments: M, 10% CH_4_; MH, 10% CH_4_ and 10% H_2_; MC, 10% CH_4_ and 5% CO_2_; MHC, 10% CH_4_, 10% H_2_ and 5% CO_2_; HC, 10% H_2_ and 5% CO_2_. Shown are means ± SD (see Supplementary Data S3 for source data).

### Hydrogenase repression limits carbon fixation under CH_4_- and H_2_-replete conditions

To better understand why CO_2_ did not stimulate growth, we harvested exponentially growing cells of *M. capsulatus*, *M. trichosporium*, and *M. infernorum* for proteomic and metabolomic analyses (time points in **Supplementary Fig. S1 & Supplementary Data S4)**. Intensity-based absolute quantification (iBAQ) analysis was performed to determine the differences in abundance of proteins representative of key metabolic enzymes within each sample **(Fig. 3, Supplementary Fig. S2 and Supplementary Data S5-7)**. In addition, label-free quantification (LFQ) analysis was performed to compare the abundance of these proteins across different treatments **(Supplementary Fig. S3-S5 and Supplementary Data S8-10)**. In the LFQ analysis we focused on the pairwise comparisons of Treatments M vs MC, M vs MH, and MC vs MHC to determine the effect of supplemental CO_2_, supplemental H_2_ in the absence of supplemental CO_2_ and supplemental H_2_ in the presence of supplemental CO_2_, respectively.

**Fig 3.**
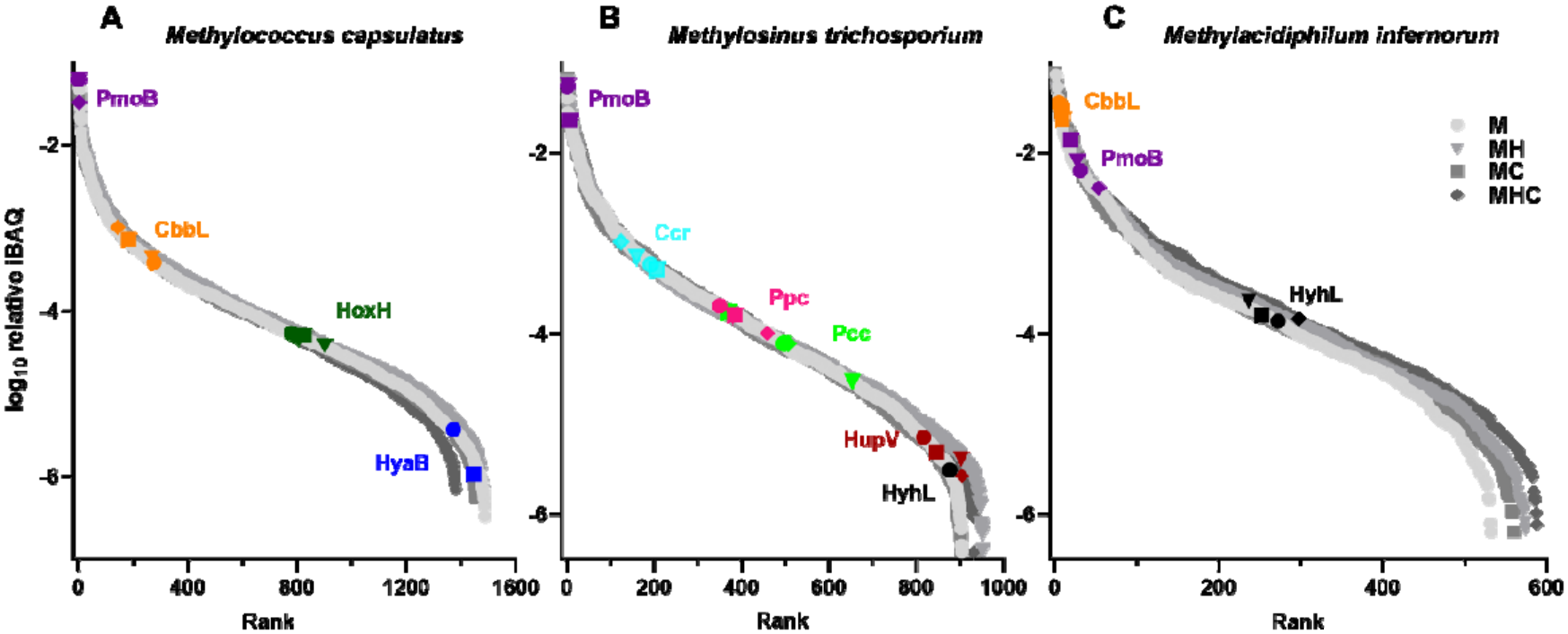
Ranked abundance of key proteins involved in CH_4_ oxidation, CO_2_ fixation and H_2_ metabolism. Treatments: M, 10% CH_4_; MH, 10% CH_4_ and 10% H_2_; MC, 10% CH_4_ and 5% CO_2_; MHC, 10% CH_4_, 10% H_2_ and 5% CO_2_. Relative iBAQ values were calculated as previously described (Shin *et al*. 2013). Shown are means (n = 4) (see Fig. S2 and Supplementary Data S5-7 for relative iBAQ values of each replicate and source data, respectively). Key proteins: PmoB, α-subunit of particulate methane monooxygenase (purple); CbbL, large subunit of ribulose-1,5-bisphosphate carboxylase/oxygenase (orange); Ppc, phosphoenolpyruvate carboxylase (pink); Pcc, Propionyl-CoA carboxylase (bright green); Ccr, Crotonyl-CoA carboxylase/reductase (cyan); HyaB, Group 1d [NiFe]-hydrogenase large subunit (dark blue); HoxH, Group 3d [NiFe]-hydrogenase large subunit (dark green); HyhL, Group 3b [NiFe]-hydrogenase large subunit (black); HupV, Group 2b [NiFe]-hydrogenase large subunit (brown). Note that several hydrogenases were not detected in the iBAQ dataset.

As expected, the particulate methane monooxygenase responsible for methane oxidation was highly abundant in all three strains, underscoring its central role in methanotrophic growth **(Fig. 3)**. Its subunits (e.g. PmoB) minimally varied in abundance across the four conditions, consistent with CO_2_ and/or H_2_ having little impact on growth **(Supplementary Fig. S2)**. The catalytic subunit of RuBisCO (CbbL), the CO_2_-fixing enzyme in the CBB cycle, varied in abundance in *M. capsulatus* and *M. infernorum*. In the latter, CbbL was highly expressed **(Supplementary Fig. S2)** and ranked among the most abundant proteins across all conditions **(Fig. 3C)**. In contrast, CbbL expression in *M. capsulatus* was clearly lower than that of PmoB and other top ranked proteins **(Fig. 3A)**. The relative differences in CbbL expression are in line with the CBB cycle being crucial for methanotrophic growth of *M. infernorum* whereas CO_2_ fixation is not the main assimilatory pathway of *M. capsulatus*. In *M. trichosporium*, the serine cycle is the primary assimilatory pathway, and CO_2_ fixation in this pathway is catalyzed by PEP carboxylase (Ppc). Despite Ppc’s prominent role in the serine cycle, its expression was orders of magnitude lower than that of PmoB across all treatments **(Fig. 3B)**, suggesting that relatively low amounts of the carboxylase were sufficient during methanotrophic growth. In addition, the two carboxylases of the EMC cycle in *M. trichosporium*, propionyl-CoA carboxylase (Pcc) and crotonyl-CoA carboxylase/reductase (Ccr), showed abundance levels orders of magnitude lower than that of PmoB across all treatments **(Fig. 3B)**. The pairwise comparison between Treatments MC and M indicated that supplemental CO_2_ did neither stimulate the expression of CbbL in *M. capsulatus* and *M. infernorum* nor the expression of Ppc, Pcc and Ccr in *M. trichosporium* **(Supplementary Fig. S3-S5)**. Nevertheless, the expression of these enzymes confirms how each genus can mediate carbon fixation and why they vary in the extent of their activities.

*M. capsulatus*, *M. trichosporium* and *M. infernorum* encode the oxygen-tolerant, membrane-bound group 1d [NiFe] hydrogenases (Hya), known to couple H_2_ oxidation with the reduction of the cellular quinone pool in aerobic H_2_-oxidizing bacteria like *Cupriavidus necator* (Lenz *et al*. 2010). However, HyaB (the large subunit of Hya) was barely detected in any of the treatments of the three methanotrophs, suggesting that the expression of this enzyme was minimal under the tested conditions in line with the gas chromatography results. It is unclear if this repression reflects that these hydrogenases would be partially inhibited by O_2_ under these conditions or instead that these strains have evolved to use H_2_ only when resources are limiting. Nevertheless, even the oxygen-insensitive group 1h [NiFe]-hydrogenase (Hhy) of *M. trichosporium* was not detected in any treatment, suggesting that physiological regulation, rather than biochemical limitations, may contribute to the limited utilization of H_2_ under the conditions tested. *M. trichosporium* and *M. infernorum* encode a soluble group 3b [NiFe] hydrogenase (Hyh) and *M. capsulatus* encodes a soluble group 3d [NiFe] hydrogenase (Hox). The latter is considered to couple H_2_ oxidation to the reduction of NAD(P)^+^ needed for CO_2_ fixation via the CBB cycle for example in *C. necator* (Burgdorf *et al*. 2005), whereas a group 3b [NiFe] hydrogenase is responsible for NAD(P)H oxidation coupled to H_2_ formation in *Mycobacterium smegmatis* (Berney *et al*. 2014). Hox expression was higher than Hya in all treatments of *M. capsulatus* **(Fig. 3A)**, but unresponsive to H_2_ or CO_2_, Hyh was expressed in *M. infernorum* but barely detected in *M. trichosporium* **(Fig. 3 and Supplementary Fig. S2; Supplementary Fig. S3-S5)**. *M. trichosporium* also encodes a putative sensory group 2b [NiFe] hydrogenase (Hup) expressed at low levels across all treatments **(Fig. 3 and Supplementary Fig. S2)**.

With respect to the metabolome, small fold changes in metabolite abundances in response to supplemental CO_2_ and/or H_2_ were observed for the three methanotrophs, *M. capsulatus*, *M. trichosporium* and *M. infernorum* **(Supplementary Fig. S6 & Supplementary Data S11)**. Specifically, CO_2_ supplementation did not result in higher levels of metabolites of either the CBB cycle in *M. capsulatus* and *M. infernorum* or the serine cycle in *M. trichosporium* **(Supplementary Data S11)**. Similarly, supplemental H_2_ in the presence or absence of supplemental CO_2_ did not significantly alter intracellular pools of ATP, NADH, NADPH or FADH_2_ in *M. capsulatus*, *M. infernorum* or *M. trichosporium* **(Supplementary Data S11)**. Collectively, metabolomics analyses revealed that supplemental CO_2_ and/or H_2_ had negligible effects on overall metabolic states of *M. capsulatus*, *M. trichosporium*, and *M. infernorum* during the early exponential phase of methanotrophic growth in our experiments. This was in line with the negligible effects of supplemental CO_2_ and H_2_ on the growth, gas consumption and protein expression of these methanotrophs **(Fig. S1, Fig. 2 and Fig. 3)**.

### Conclusions

Our results demonstrate that CO_2_ fixation is widespread across phylogenetically and physiologically diverse aerobic methanotrophs. We confirmed this through definitive isotope experiments supported by proteomic detection of the carboxylases responsible, supporting previous observations that CO_2_ is an additional or sole source of carbon during growth on CH_4_ as an energy source (Yang *et al*. 2013, Awala *et al*. 2021, Henard *et al*. 2021). Yet the methanotrophs remained a net source of CO_2_ under all conditions tested. This reflects that methanotrophs dissimilate CH_4_ to CO_2_ (Equation 1) to conserve the energy needed for assimilation and thus growth (indicated as unit biomass [CH_2_O] in Equation 2).

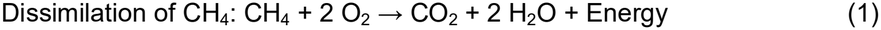

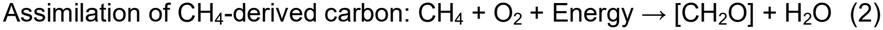

The stoichiometry of the overall assimilation remains unchanged if exogenous CO_2_ is fixed rather than CH_4_-derived organic carbon (e.g., formaldehyde or formate), since the reduction of CO_2_ to [CH_2_O] requires reductant (i.e., metabolic hydrogen H) derived from the oxidation of ‘additional’ CH_4_ (Equations 3 + 4).

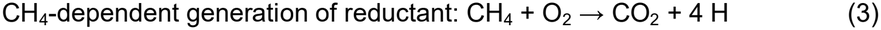

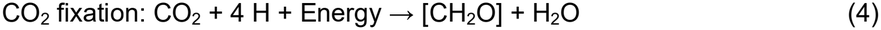

Thus, because of the energy demand for growth, methanotrophs will always be net-producer of CO_2_ if CH_4_ is used as the only source of energy and reductant, independent of the carbon fixation pathways differing between phylogenetically distinct methanotrophs. Increasing its contribution to biomass alone is unlikely to substantially improve carbon efficiency unless additional energy and reductant are supplied.

Hydrogen supplementation is the most promising strategy to steer these equilibria such that methanotrophs simultaneously co-consume CH_4_ and CO_2_. This reflects that this gas is abundant in industrially-relevant waste gas streams (Molitor *et al*. 2016; Kohtz *et al*. 2026), can support aerobic respiration and carbon fixation of diverse organisms, and is known to be used by both proteobacterial and verrucomicrobial methanotrophs (Hanczár *et al*. 2002; Burgdorf *et al*. 2005; Lenz *et al*. 2010; Carere *et al*. 2017; Mohammadi et al. 2017; Guo *et al*. 2025). Yet under the most industrially desirable conditions of high CH_4_ and O_2_ levels, we did not observe H_2_-enhanced growth, H_2_ consumption, or significant hydrogenase expression for any of the tested strains. Given that neither the oxygen-tolerant and oxygen-insensitive hydrogenases of these organisms were expressed, this repression of H_2_ metabolism appears more consistent with physiological regulation than an intrinsic inability of these enzymes to function in the presence of O_2_, although O_2_ availability and CH_4_ abundance may both be key regulators. This is also consistent with the observation that the verrucomicrobial methanotroph *Methylacidiphilum fumariolicum* SolV uses an oxygen-insensitive hydrogenase (Hhy, as also encoded in *M. trichosporium*) to grow autotrophically on H_2_ and CO_2_ alone (Mohammadi et al. 2017; Schmitz et al. 2020). Thus, mixotrophic growth on industrially-relevant levels of CH_4_, CO_2_, H_2_, and O_2_ appears to be physiologically possible, but was not selected for in these strains. This likely reflects that the strains tested have evolved primarily to use H_2_ as an alternative rather than simultaneous energy source to methane, potentially as a strategy to cope with resource variability in their natural environments.

Three possibilities may enable conversion of mixed waste gases using methanotrophs. The first is to use process conditions that induce hydrogenase expression, such as lower O_2_ or CH_4_ availability, noting this may be sometimes induced by high biological oxygen demand in methanotrophic bioreactors. An alternative is to experimentally evolve or genetically engineer existing methanotrophic chassis, notably *M. capsulatus*, for example to depress hydrogenases, alter electron flow, and/or replace oxygen-tolerant with oxygen-insensitive hydrogenases. However, it is likely that some genuine mixotrophic methanotrophs have evolved to co-consume CH_4_, CO_2_, and H_2_ under aerobic conditions; such strains may already unknowingly exist in culture collections or might be preferentially isolated from environments with high mixed gas concentrations (e.g. coal seams, biogas plants, volcanic deposits) (Kohtz *et al*. 2026). Our isotopic fractionation-based semi-quantitative CO_2_-fixation screening described in this study could be a valuable tool in the search for suitable mixotrophic methanotrophs in the future.

## Data availability

The mass spectrometry proteomics data have been deposited to the ProteomeXchange Consortium via the PRIDE partner repository with the dataset identifier PXD086094.

## Acknowledgments

We thank Astrid Stubbusch for assistance with the identification of [NiFe] hydrogenase groups in the proteomics datasets. We thank Thanavit Jirapanjawat for technical assistance with gas chromatography. We also thank Komal Kannan Sivaraman, Erwin Tanuwidjaya and Tasha Lumbantobing for their assistance with proteomics analysis. This study used BPA-enabled (Bioplatforms Australia) / NCRIS-enabled (National Collaborative Research Infrastructure Strategy) infrastructure located at the Monash Proteomics and Metabolomics Platform. This work was further supported by Monash eResearch capabilities, including Research Data Storage and Nectar Research Cloud.

## Author contributions

C.G. conceived this study. C.G., N.A., P.M.L., S.J., O.S., P.L.M.C., J.S, H.L, I.H., C.K.B., K.J.J., S.I.A., and S.K.R. designed experiments and interpreted data. N.A. and W.W.W. conducted experiments. N.A., O.S., C.G., and P.M.L. wrote the paper with input from all authors.

