## Supplementary information for "Carbon dioxide fixation is widespread in aerobic methanotrophs but limited by hydrogenase repression"

* Correspondence should be addressed to chris.greening@monash.edu

**Dataset S1 (xlsx).** Isotope fractionation data.

**Dataset S2 (xlsx).** Growth measurement data.

**Dataset S3 (xlsx).** Gas measurement data.

**Dataset S4 (xlsx).** ODs for proteomic cultures.

**Dataset S5 (xlsx).** *Methylococcus capsulatus* proteomics iBAQ

**Dataset S6 (xlsx).** *Methyosinus trichosporium* proteomics iBAQ.

**Dataset S7 (xlsx).** *Methylacidiphilum infernorum* proteomics iBAQ.

**Dataset S8 (xlsx).** *Methylococcus capsulatus* proteomics LFQ.

**Dataset S9 (xlsx).** *Methyosinus trichosporium* proteomics LFQ.

**Dataset S10 (xlsx).** *Methylacidiphilum infernorum* proteomics LAQ.

**Dataset S11 (xlsx).** Metabolomics data.

**Table S1:** Closed batch growth characteristics of *Methylococcus capsulatus* Bath (Mcap), *Methylosinus trichosporium* OB3b (Mtri), *Methylacidiphilum infernorum* IT5 (Minf), and *Methylacidiphilum caldifontis* IT6 (Mcal). P-values indicate pairwise comparisons: MC, M vs MC; MH, M vs MH; and MHC, MC vs MHC.

| **MOB** | **Tr.** | **Growth yield (∆OD_600_)** | | |  |  | **Specific growth rate (h^-1^)** | | |
| --- | --- | --- | --- | --- | --- | --- | --- | --- | --- |
|  |  | **Mean** | **SD** | **p** |  |  | **Mean** | **SD** | **p** |
| Mcap | M | 0.839 | 0.036 | n.a. |  |  | 0.1611 | 0.0187 | n.a. |
|  | MC | 0.822 | 0.026 | 0.4765 |  |  | 0.1762 | 0.0122 | 0.2310 |
|  | MH | 0.880 | 0.010 | 0.1118 |  |  | 0.1744 | 0.0037 | 0.2973 |
|  | MHC | 0.866 | 0.034 | 0.0913 |  |  | 0.1843 | 0.0089 | 0.4363 |
| Mtri | M | 0.737 | 0.096 | n.a |  |  | 0.1062 | 0.0136 | n.a. |
|  | MC | 0.759 | 0.130 | 0.7768 |  |  | 0.1112 | 0.0149 | 0.6185 |
|  | MH | 0.662 | 0.067 | 0.3467 |  |  | 0.1167 | 0.0069 | 0.3143 |
|  | MHC | 0.640 | 0.058 | 0.1524 |  |  | 0.1127 | 0.0115 | 0.8871 |
| Minf | M | 0.2840 | 0.0123 | n.a. |  |  | 0.0494 | 0.0019 | n.a. |
|  | MC | 0.2865 | 0.0091 | 0.8145 |  |  | 0.0501 | 0.0016 | 0.5361 |
|  | MH | 0.2830 | 0.0175 | 0.9300 |  |  | 0.0490 | 0.0012 | 0.7457 |
|  | MHC | 0.2740 | 0.0151 | 0.2225 |  |  | 0.0486 | 0.0009 | 0.1598 |
| Mcal | M | 0.358 | 0.0147 | n.a. |  |  | 0.0475 | 0.0003 | n.a. |
|  | MC | 0.3773 | 0.0578 | 0.4724 |  |  | 0.0533 | 0.0006 | 0.0048 |
|  | MH | 0.3820 | 0.0017 | 0.5604 |  |  | 0.0478 | 0.0034 | 0.8580 |
|  | MHC | 0.404 | 0.0502 | 0.5028 |  |  | 0.0503 | 0.0012 | 0.0761 |

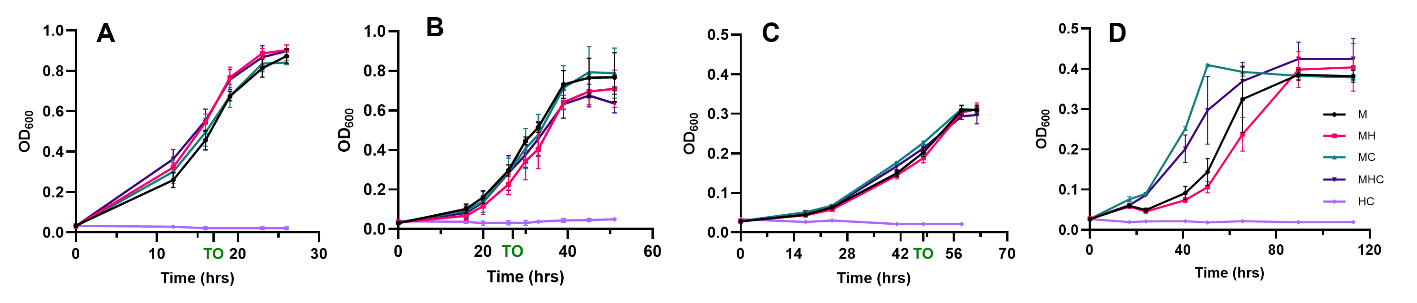

**Fig. S1. Growth of *Methylococcus capsulatus* Bath (A), *Methylosinus trichosporium* OB3b (B), *Methylacidiphilum infernorum* IT5 (C) and *Methylacidiphilum caldifontis* IT6 (D).** Treatments: M, 10 % CH_4_; MH, 10 % CH_4_ and 10 % H_2_; MC, 10 % CH_4_ and 5 % CO_2_; MHC, 10 % CH_4_, 10 % H_2_ and 5 % CO_2_; HC, 10 % H_2_ and 5 % CO_2_. Shown are means ± SD (see Supplementary Data S2 for source data). TO on the x-axis in graphs A-C indicates the time point corresponding to the early exponential phase that was selected for cell harvesting in the separate proteomics and metabolomics experiments. Note that the cultures shown in this figure were not used for the subsequent omics analyses

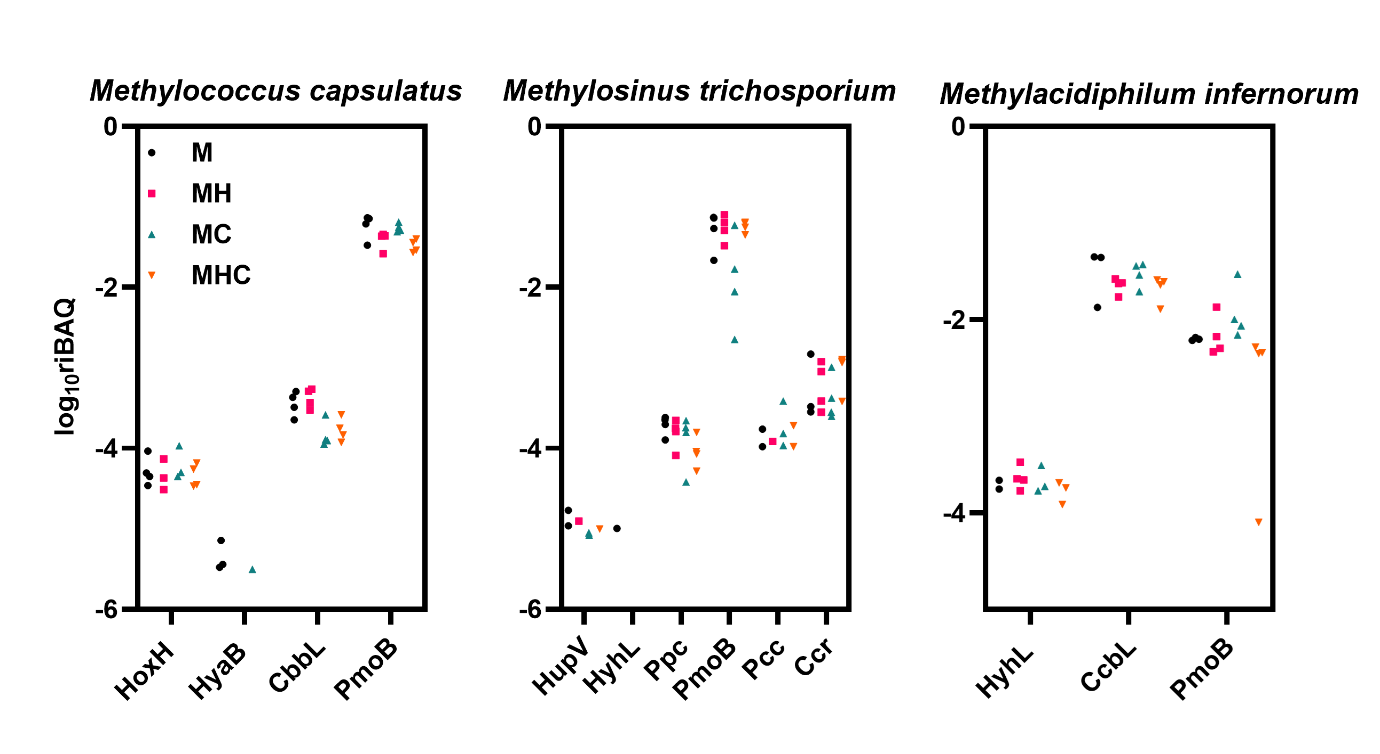
**Fig. S2. Differential abundance of key proteins involved in CH_4_ oxidation, CO_2_ fixation and H_2_ metabolism within samples based on relative intensity-based absolute quantification (riBAQ).** Treatments: M, 10% CH_4_; MH, 10% CH_4_ and 10% H_2_; MC, 10% CH_4_ and 5% CO_2_; MHC, 10% CH_4_, 10% H_2_ and 5% CO_2_. Relative iBAQ values were calculated as previously described (Shin *et al.* 2013). Key proteins: PmoB, α-subunit of particulate methane monooxygenase; CbbL, large subunit of ribulose-1,5-bisphosphate carboxylase/oxygenase; Ppc, phosphoenolpyruvate carboxylase; Pcc, Propionyl-CoA carboxylase; Ccr, Crotonyl-CoA carboxylase/reductase; HyaB, Group 1d [NiFe]- hydrogenase large subunit; HoxH, Group 3d [NiFe]- hydrogenase large subunit; HyhL, Group 3b [NiFe]- hydrogenase large subunit; HupV, Group 2b [NiFe]-hydrogenase large subunit. Note that several hydrogenases were not detected in the iBAQ dataset.

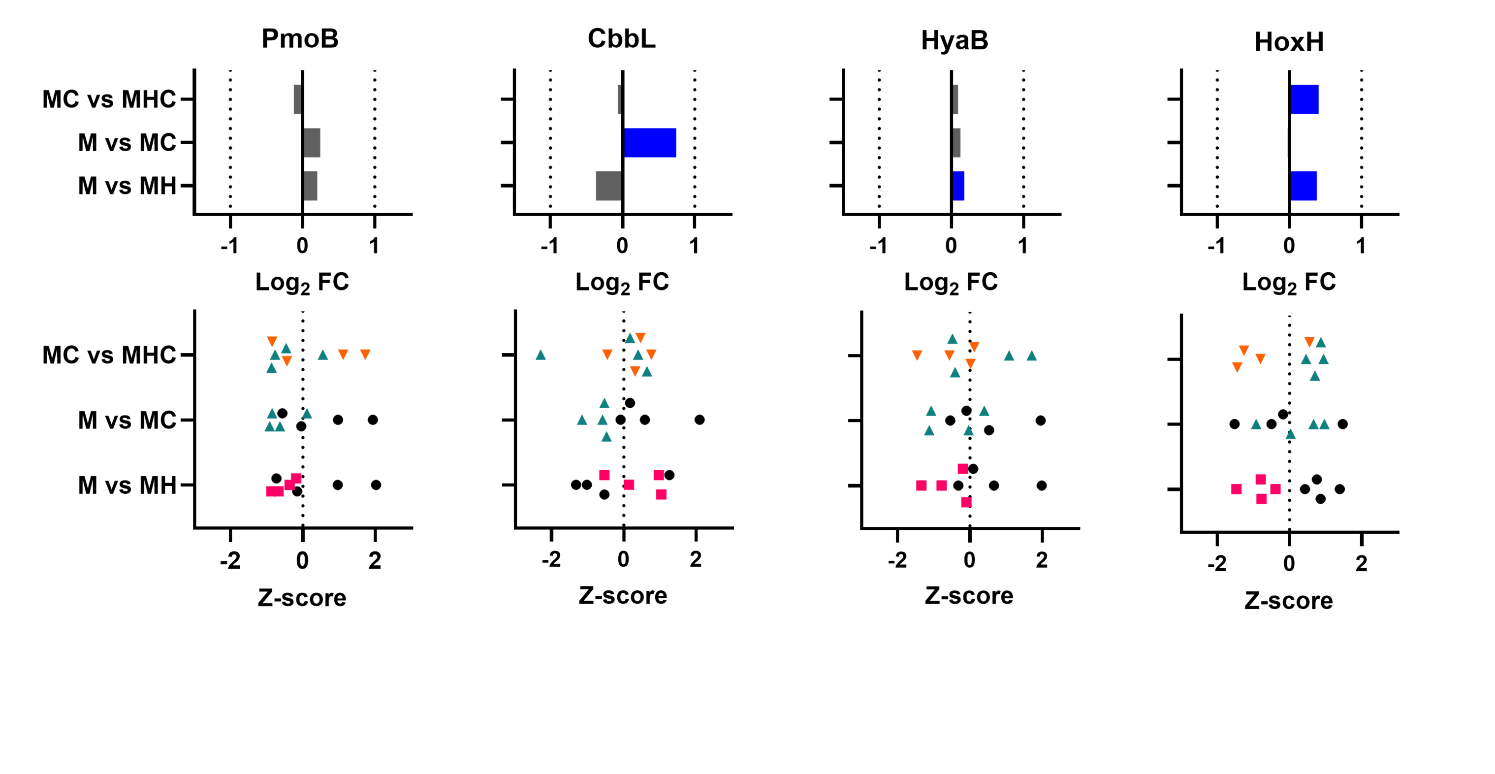

**Fig. S3. Differential abundance of key proteins involved in CH_4_ oxidation, CO_2_ fixation and H_2_ metabolism across treatments based on label-free quantification (LFQ) in *Methylococcus capsulatus*.** Treatments: M, 10% CH_4_; MH, 10% CH_4_ and 10% H_2_; MC, 10% CH_4_ and 5% CO_2_; MHC, 10% CH_4_, 10% H_2_ and 5% CO_2_. The top panels show pairwise comparisons of differential protein abundance expressed as log₂ fold change (log₂FC), with statistically significant differences (p< 0.05) indicated by blue bars. The bottom panels show Z-score-normalized protein abundance profiles of individual replicates in pairwise comparisons. Key proteins: PmoB, α-subunit of particulate methane monooxygenase; CbbL, large subunit of ribulose-1,5-bisphosphate carboxylase/oxygenase; HyaB, Group 1d [NiFe]- hydrogenase large subunit; HoxH, Group 3d [NiFe]- hydrogenase large subunit. Treatment-specific symbols are the same as in Fig. S2: M, black circles; MH, pink squares; MC, turquoise triangles-up; MHC, orange triangles-down.

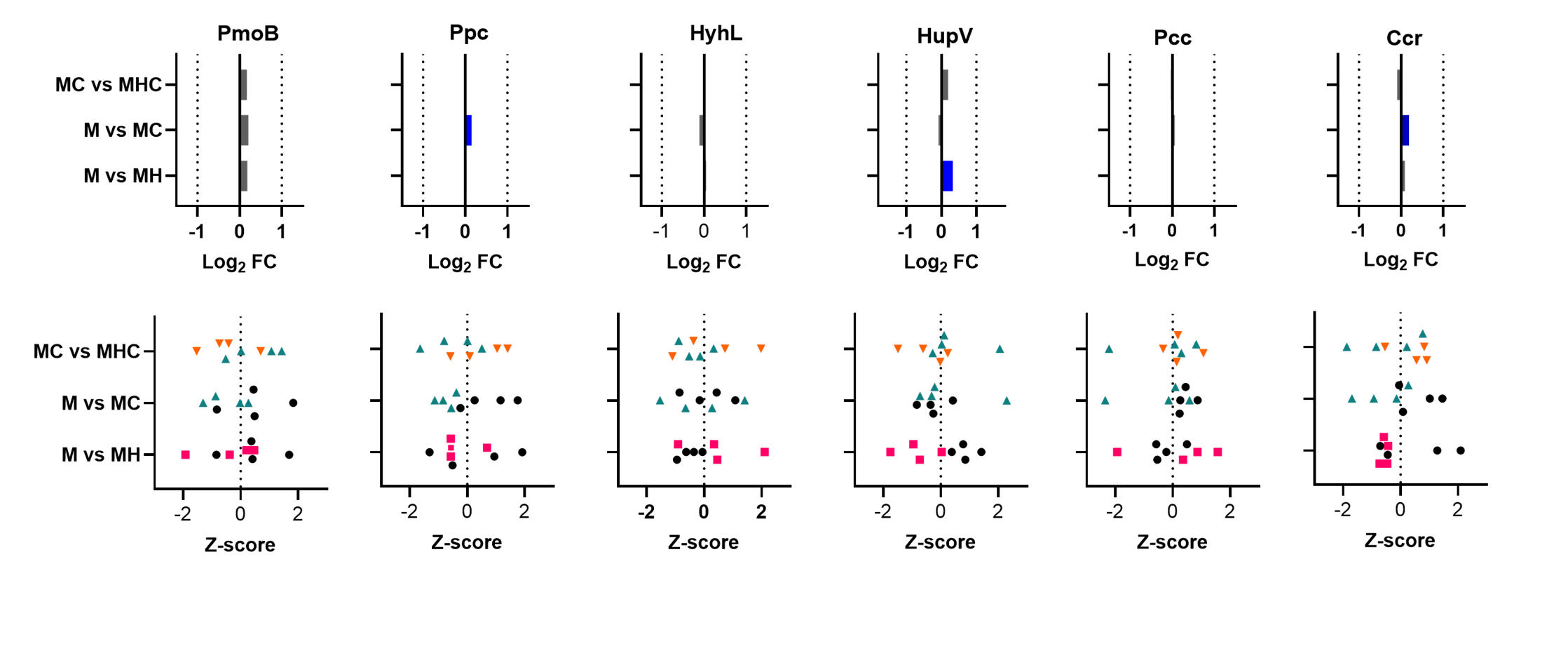

**Fig. S4. Differential abundance of key proteins involved in CH_4_ oxidation, CO_2_ fixation and H_2_ metabolism across treatments based on label-free quantification (LFQ) in *Methylosinus trichosporium*.** Treatments: M, 10% CH_4_; MH, 10% CH_4_ and 10% H_2_; MC, 10% CH_4_ and 5% CO_2_; MHC, 10% CH_4_, 10% H2 and 5% CO2. The top panels show pairwise comparisons of differential protein abundance expressed as log₂ fold change (log₂FC), with statistically significant differences (p< 0.05) indicated by blue bars. The bottom panels show Z-score-normalized protein abundance profiles of individual replicates in pairwise comparisons. Key proteins: PmoB, α-subunit of particulate methane monooxygenase; Ppc, phosphoenolpyruvate carboxylase; HyhL, Group 3b [NiFe]- hydrogenase large subunit; HupV, Group 2b [NiFe]-hydrogenase large subunit; Pcc, Propionyl-CoA carboxylase; Ccr, Crotonyl-CoA carboxylase/reductase. The Group 1d and 1h [NiFe]-hydrogenases were not reliably detected in the unimputed dataset. Treatment-specific symbols are the same as in Fig. S2: M, black circles; MH, pink squares; MC, turquoise triangles-up; MHC, orange triangles-down.

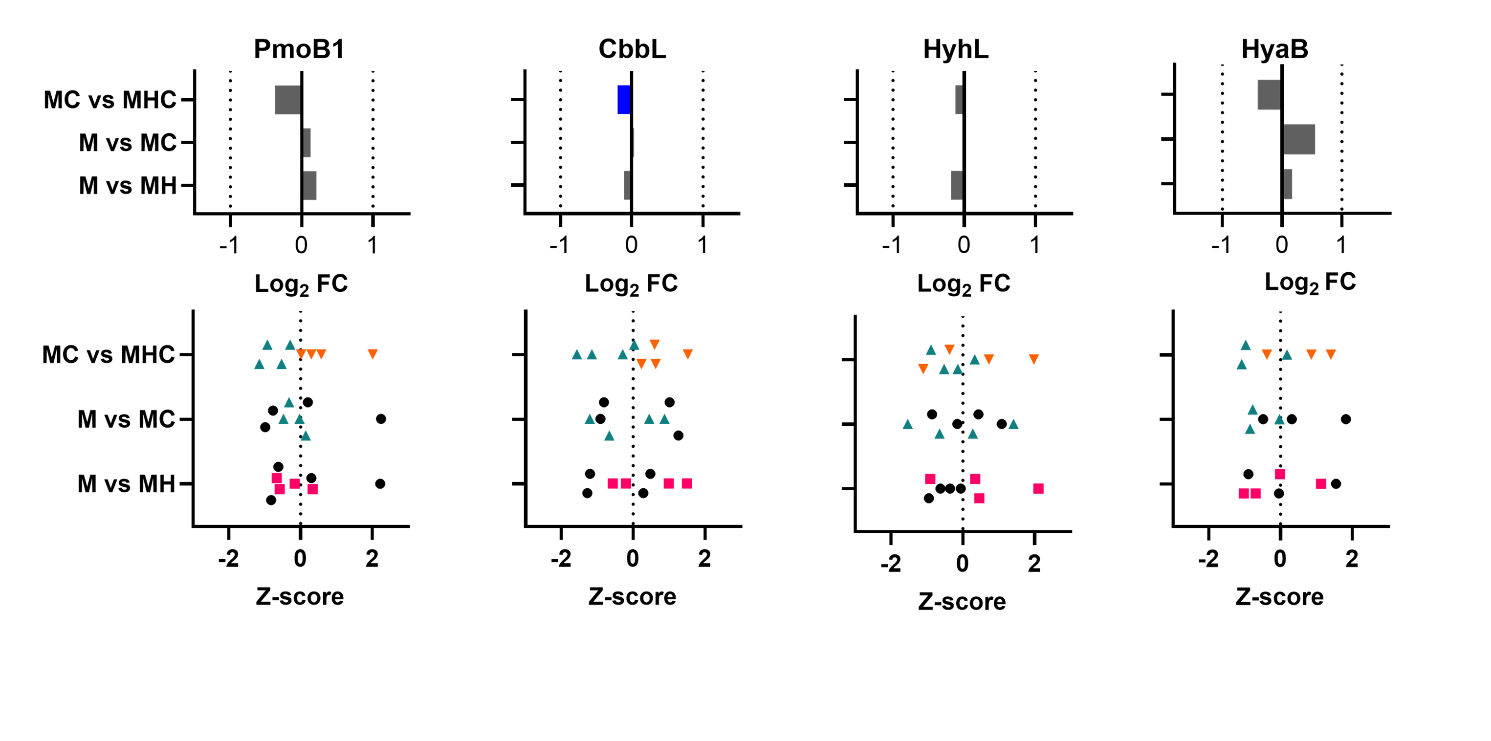

**Fig. S5. Differential abundance of key proteins involved in CH_4_ oxidation, CO_2_ fixation and H_2_ metabolism across treatments based on label-free quantification (LFQ) in *Methylacidiphilum infernorum*.** Treatments: M, 10% CH_4_; MH, 10% CH_4_ and 10% H_2_; MC, 10% CH_4_ and 5% CO_2_; MHC, 10% CH_4_, 10% H_2_ and 5% CO_2_. The top panels show pairwise comparisons of differential protein abundance expressed as log₂ fold change (log₂FC), with statistically significant differences (p< 0.05) indicated by blue bars. The bottom panels show Z-score-normalized protein abundance profiles of individual replicates in pairwise comparisons. Key proteins: PmoB, α-subunit of particulate methane monooxygenase; CbbL, large subunit of ribulose-1,5-bisphosphate carboxylase/oxygenase; HyaB, Group 1d [NiFe]- hydrogenase large subunit; HyhL, Group 3b [NiFe]- hydrogenase large subunit. Treatment-specific symbols are the same as in Fig. S2: M, black circles; MH, pink squares; MC, turquoise triangles-up; MHC, orange triangles-down.

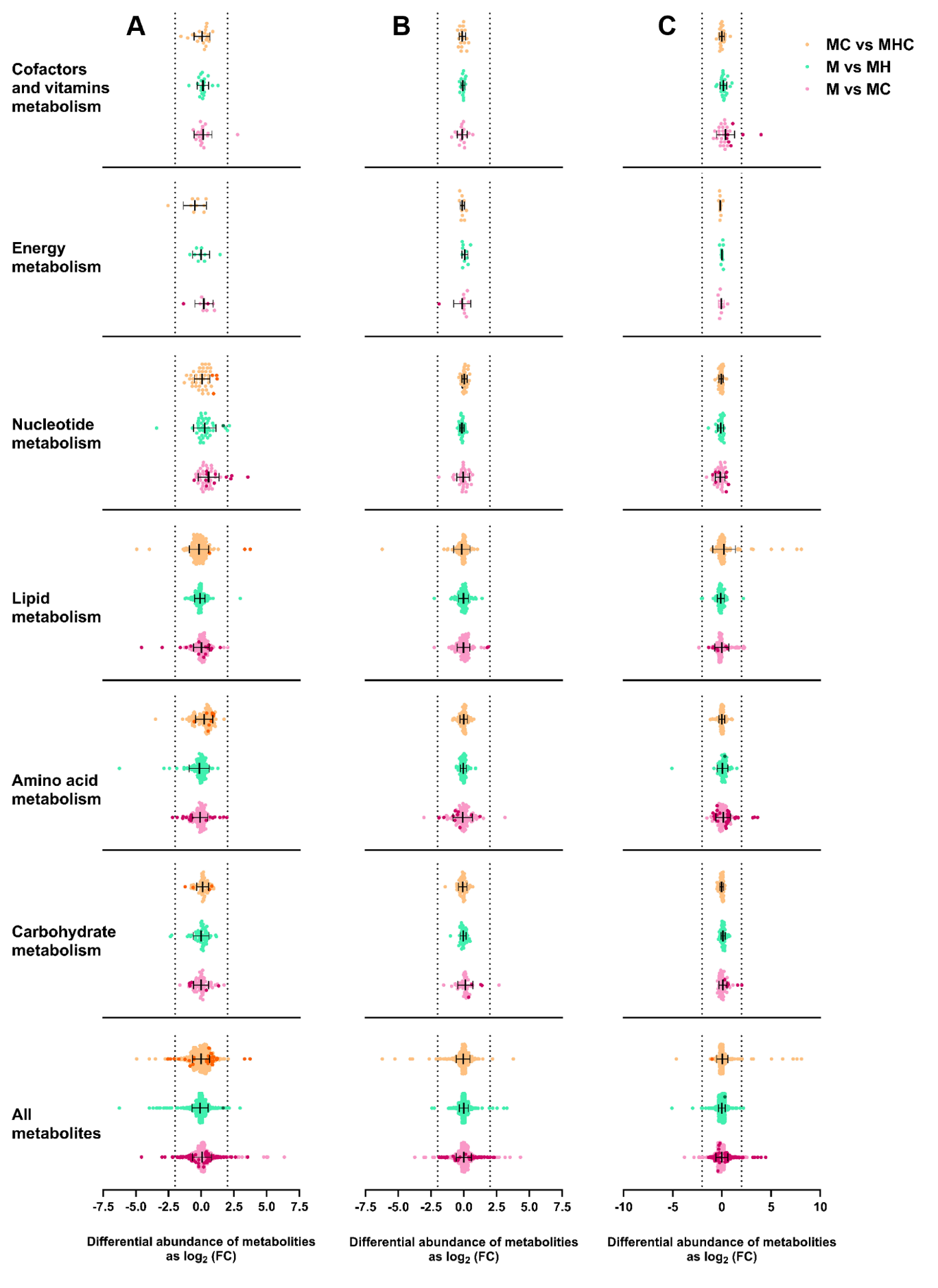
**Fig. S6. Species-specific comparative metabolomics analysis of *Methylococcus capsulatus* (A), *Methylosinus trichosporium* (B) and *Methylacidiphilum infernorum* (C).** Comparative metabolomic analysis of the three methanotrophs during early exponential phase (as indicated by TO on the x-axis of Fig. S1) are shown as three comparisons between condition M (10% CH_4_), MH (10% CH_4_ and 10% H_2_), MC (10% CH_4_ and 5% CO_2_) and MHC (10% CH_4_, 10% H_2_ and 5% CO_2_). Metabolites with statistically significant abundance across comparisons (-log10 P-value > 2) are shown with dark-coloured dots while metabolites that were not statistically significant are shown with lighter shades. The fold change (FC) threshold is shown with black dotted lines (FC > ±2 (log2)).
